# Age-related enhancement of beta desynchronization during smartphone use

**DOI:** 10.64898/2026.11.29.765322

**Authors:** Wenyu Wan, Oyku Gurcan, K Richard Ridderinkhof, Arko Ghosh

## Abstract

In conventional laboratory button-press tasks, age-related behavioural slowing is accompanied by an exaggeration of movement-related beta-band modulation. Here, we recorded beta oscillations time-locked to spontaneous smartphone touchscreen interactions in 64 individuals aged 20 to 81. Smartphone interaction speed decreased with age as expected. When age and interaction speed were used simultaneously as predictors, beta desynchronization correlated with age but not with interaction speed, while beta rebound showed a tendency toward association with interaction speed but not age. The power of beta oscillations derived from movement free periods were unrelated to age or interaction speed. Our findings suggest that beta desynchronization and interaction speed capture distinct, complementary dimensions of the ageing process. Age-related changes in beta desynchronization likely reflect biological processes such as shifts in inhibitory tone or neuromodulation that are not simply expressed in the speed of everyday motor behaviour. Neural and behavioural markers of ageing therefore offer non-overlapping windows onto the ageing process, and tracking both simultaneously is necessary for a comprehensive account of how ageing unfolds in daily life.

## Introduction

Behavioral slowing is a hallmark of aging. Age-related slowing is well established in laboratory tasks, and now there is rising evidence of slowing in real-world behavior (Birren & Fisher, 1995; Ceolini et al., 2022). Given well-documented age-related alterations in brain structure and function, a natural question is whether such neural changes simply support motor behaviour in advanced age, consistent with a compensatory role, or whether they reflect a collection of biological changes independent of ongoing behavioural demands (Cabeza et al., 2002; Koen & Rugg, 2019; Mattay et al., 2002; Onofrj et al., 2001; Rossiter et al., 2014).

A candidate mechanism underlying age-related behavioural slowing involves beta oscillations generated by the sensorimotor cortex. These oscillations carry a status quo signal that suppresses motor output, and they desynchronize transiently around the time of voluntary movement (Engel & Fries, 2010). Experimentally boosting beta oscillations slows movement, underscoring their inhibitory role (Pogosyan et al., 2009). In older adults, this desynchronization is exaggerated relative to younger individuals during instructed motor tasks (Bardouille & Bailey, 2019; Heinrichs-Graham & Wilson, 2016; Toledo et al., 2016). This exaggeration has been linked to elevated resting beta power in advanced age, as if a greater reduction in oscillatory activity is required to initiate movement against a stronger inhibitory background (Heinrichs-Graham & Wilson, 2016; Rossiter et al., 2014). This exaggeration could be interpreted as a compensatory response supporting motor performance in advanced age, yet direct evidence that it scales with behavioural output rather than age per se remains limited (Toledo et al., 2016). Alternatively, age-related differences in beta modulation may occur independently of motor behavior. Such age changes may index, for example, underlying changes in sensorimotor network function, inhibitory processing, neuromodulation, or other age-associated factors (Barone & Rositer, 2021). Importantly, a neural response that increases with age need not scale with behavioural slowing to be functionally relevant: it could reflect altered neural processing, or even compensation that helps maintain performance rather than improve it. Distinguishing these possibilities requires examining neural modulation and behavioural output simultaneously.

Whether beta desynchronization is similarly exaggerated during everyday behaviour as observed in the instructed tasks, and whether any such exaggeration is driven by age independently of ongoing behavioural demands, remains an open question. Smartphone touchscreen interactions offer a fresh avenue to address beta oscillations and aging. Smartphone behavioural slowing with advanced age is visible in this everyday behaviour, and the touchscreen interaction timestamps provide precise temporal markers for examining movement-related neural oscillations (Ceolini et al., 2022; Huber & Ghosh, 2021). Sensorimotor beta desynchronization and rebound are visible surrounding each interaction (Kock et al., 2023; Wan & Ghosh, 2026). Here we ask whether these neural dynamics reflect the demands of ongoing motor behaviour, the aging status of the individual, or both, by examining age and interaction speed as simultaneous predictors of the movement-related beta modulation.

## Results

### Age-related behavioral slowing of smartphone interactions

Participants exhibited wide inter-individual variability of smartphone interaction speeds (Median = 0.967 s, SD = 0.298). A simple linear regression (F(1,51) = 14.216, p <0.001, adjusted R^2^ =0.203) confirmed that older age was significantly associated with slower smartphone interactions (β=0.007, SE=0.002, t(51)=3.668, p <0.001).

### Beta desynchronization surrounding smartphone interaction

The grand-averaged beta power time-locked to smartphone touchscreen interaction event showed desynchronization around the touch, followed by a rebound (Fig. 1C, left). Based on the grand average, beta power began to decrease ∼ 1.5 s before the touch. It reached a minimum of - 0.505 dB at ∼ 0.2 s before the touch and a maximum of 0.053 dB at ∼ 0.4 s after the touch. The grand-averaged beta power aligned to the ERD peak showed a similar pattern (Fig. 1C, right), with a minimum of -0.760 dB and a maximum of 0.096 dB. Subsequent analyses focused on ERD peak-locked activity, which minimizes the influence of inter-individual differences in the latency of beta desynchronization relative to the touch.

**Figure 1.**
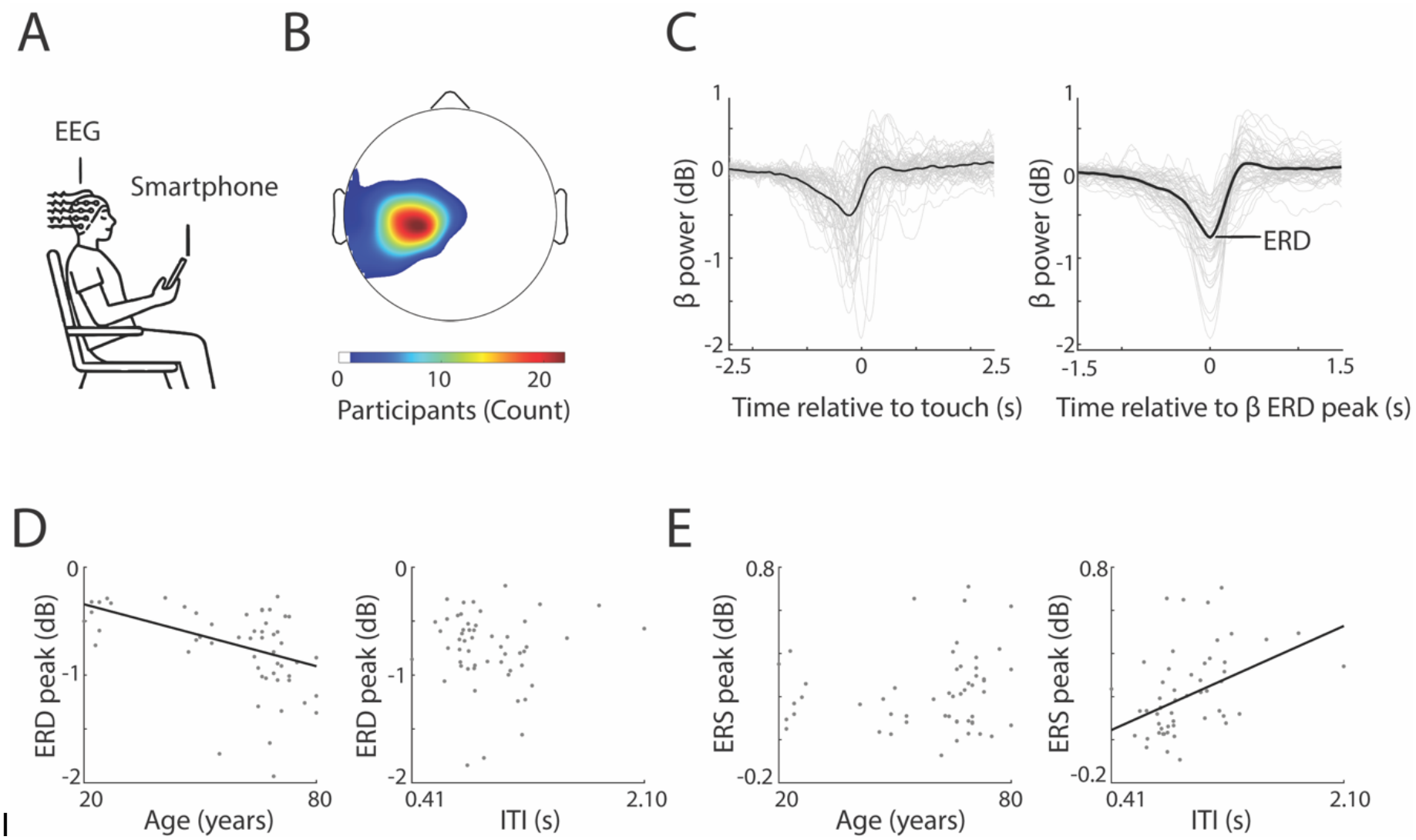
Age-related exaggeration of beta-band desynchronization during smartphone use. (A) Illustration of the experimental setup. Participants used their smartphones while EEG was recorded. Timestamps of touchscreen touches were recorded in the background by an app installed on each participant’s personal smartphone. (B) We focused on beta-band oscillations detected over the sensorimotor cortex. For each participant, one electrode was picked from the left sensorimotor area based on the most prominent beta ERD in the region of interest. The locations chosen are displayed along with the corresponding counts. (C) Group-level beta power time-locked to smartphone interaction event (left) and to the ERD peak (right), shown as thick lines. Thin lines show beta power for individual participants. (D) Adjusted response (partial regression) plots of ERD peak against age (left, controlling for median inter-touch interval (ITI)) and median inter-touch interval (ITI) (right, controlling for age). Each dot represents one participant. Partial regression lines are shown for significant correlations. (E) Same as (D), but for the ERS peak. Note, the peaks were derived at the level of individual waveforms.

### Event-related desynchronization relates to age but not the interaction speed

To examine how beta modulation relates to age and smartphone interaction speed, we fit robust multiple linear regression models predicting ERD and ERS. The regression model for ERD was significant (F(2,50) = 8.317, p <0.001, adjusted R^2^ =0.220), and revealed a negative association with age (β = −0.010, SE =0.003, t(50) = −3.402, p =0.001), but not with median ITI (β = -0.036, SE = 0.165, t(50) = −0.222, p =0.826). Thus, older adults showed stronger ERD, but ERD strength was not related to smartphone interaction speed. The regression model for ERS was significant as well (F(2,50) = 8.078, p <0.001, adjusted R^2^ =0.214), and ERS showed the opposite pattern: it was significantly associated with median ITI (β = 0.286, SE =0.091, t(50) = 3.133, p = 0.003), but not with age (β = 0.001, SE =0.002, t(50) = 0.712, p = 0.480).

### Temporal distribution of age-related beta-modulation

To track how the effects of age and behavior changed over time, we fitted robust linear models at each time point within a window aligned to each participant’s ERD minimum (−1.5 to +1.5 s). Consistent with the peak-based results, beta power was significantly negatively associated with age from about −0.8 to ∼0.2 s relative to the ERD peak (Fig. 2, left), whereas no significant association was found with median ITI (Fig. 2, insert).

**Figure 2.**
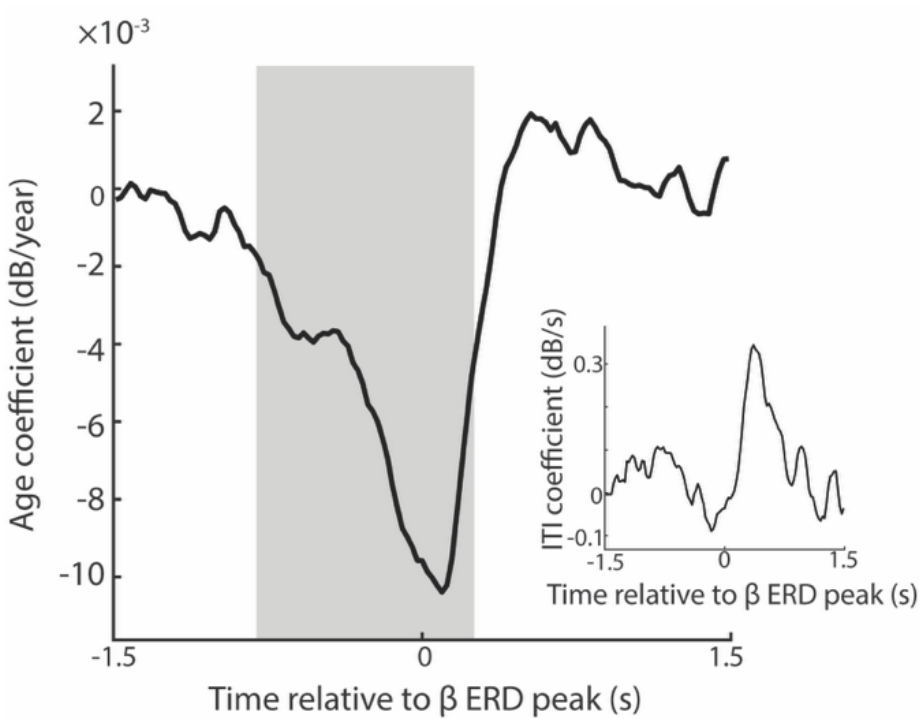
Mass univariate analysis of beta-band modulation during smartphone use. Main: age-related coefficients for beta power time-locked to the ERD peak. Shaded areas indicate significant time periods (multiple comparisons corrected using temporal clusters, p < 0.05). Insert: same as main, but coefficients for median ITI.

### Beta power in the movement free periods is unrelated to aging and interaction speed

Our final analysis showed that the age-related modulations of beta oscillations were unlikely to be driven by differences in a general rise in beta power. The regression model with the movement free beta power as the dependent variable was not significant (F(2,50) = 3.077, p=0.055, adjusted R^2^ =0.074, β_age_ = -0.001, SE = 0.001, t(50) = -1.958, p = 0.056, β_ITI_ = −0.034, SE = 0.040, t(50) = 0.840, p = 0.405).

## Discussion

Spontaneous smartphone interactions are accompanied by an age-related exaggeration of beta desynchronization. Although behavioural slowing and enhanced beta desynchronization co-occur in advanced age, suggesting a possible compensatory relationship, our regression analysis indicates that movement-related beta desynchronization captures an aspect of ageing not reflected in the speed of ongoing behaviour.

Prior work points to a range of possibilities as to why beta desynchronization surrounding movements may be exaggerated in advanced age. It may reflect a form of neural inefficiency stemming from deterioration of inhibitory processes, a reduction in incoming sensory information, or an attempt to overcome other age-related brain changes (Barone & Rositer, 2021; Heinrichs-Graham & Wilson, 2016; Tan et al., 2016; Toledo et al., 2016; Wilson et al., 2014). Our findings do not distinguish between these possibilities. However, the absence of an age association with beta power from movement free periods suggests that the movement-related effect is not simply a reflection of age differences in resting beta power in this sample (Heinrichs-Graham & Wilson, 2016).

Whether enhanced desynchronization reflects compensation, altered neural processing, or other age-associated changes remains an open question. The age-related modulation appears selective to the desynchronization phase. Whereas beta desynchronization correlated with age but not interaction speed, the ERS peak showed the opposite pattern, with faster individuals exhibiting smaller rebound amplitudes independently of age. This dissociation suggests that the two components of beta modulation are differentially sensitive to ageing and behavioural demands respectively, though the ERS-behaviour link should be interpreted cautiously given its absence in the mass-univariate analysis. The link may be sensitive to temporal jitter which is overcome by the selective analysis of ERS peak. However, a selective effect of ageing on beta desynchronization, sparing the rebound, is in line with prior laboratory observations in which age-related links are stronger for the ERD than the ERS (Bardouille & Bailey, 2019). This pattern may reflect age-related changes in GABAergic inhibition, which have been specifically linked to beta desynchronization rather than the rebound (Hall et al., 2011).

Beta oscillations captured during instructed tasks are an emerging marker for tracking neural trajectories of healthy ageing and disease (Mattay et al., 2002; Tatti et al., 2026). Beta oscillations tethered to spontaneous smartphone interactions open the possibility of monitoring sensorimotor circuit function during real-world behaviour continuously and unobtrusively. A comprehensive account of ageing trajectories therefore requires that both behavioural output and neural signals are traced in tandem, as they offer non-overlapping information about the ageing process.

## Methods

The present study reports a new analysis of data from an existing dataset in which participant use their smartphone while EEG recording about 80 min. The experimental procedures and datasets have been described in detail elsewhere (Wan & Ghosh, 2026; Wan et al., 2025), so we introduced them briefly below.

### Participants

Sixty-four participants (aged 20-81 years; 40 females) were recruited from a participant pool via the “agestudy.nl” research platform (Ceolini et al., 2022). None reported neurological or psychiatric disorders during screening at enrollment. Eleven participants were excluded due to changes in self-reported health status (n = 4), missing smartphone data during the EEG recordings (n = 2), poor ICA decomposition (n=1), or poor smartphone-lab clock alignment (n = 4), remaining 53 participants for the final analysis. All participants provided written informed consent and this study was approved by the Ethics Committee of Psychology at Leiden University (ERB-reference number: 2020-02-14-Ghosh, dr. A.-V2-2044).

We conducted sensitivity power analysis to determine the minimum effect size detectable with the current sample in G*Power 3.1 (N = 53, a = .05, power = .80). For a fixed linear multiple regression model (R^2^ increase), the current design was sensitive to effects f^2^ ≥ 0.15 (partial R^2^ = .13, partial r = .37), corresponding to a medium effect size.

### Smartphone interaction speed

The timestamp of each smartphone touchscreen interaction was recorded in UTC milliseconds by an app at background (TapCounter, QuantActions AG). Because the smartphone clock may differ from the laboratory EEG clock, we corrected it as described previously (Wan & Ghosh, 2026; Wan et al., 2025). For each participant, inter-tap intervals (ITIs) were calculated between consecutive smartphone interactions, and the medium ITI was used as an index of smartphone interaction speed, with short ITI indicating fast smartphone interaction speed.

To examine whether smartphone interaction speed change with age, we performed a simple linear regression with age as the predictor and median ITI as the outcome.

### EEG recording and preprocessing

EEG data was recorded with a 64-channel active EEG cap with customized equidistant layout (AntiCap Snap, EasyCap GmbH, Wörthsee, Germany). EEG signals were referenced to the vertex and amplified using a BrainAmp amplifier (Brain Products GmbH, Gilching, Germany), digitized at a sampling rate of 1 kHz.

We preprocess the data using the EEGlab toolbox and custom scripts on MATLAB 2023b (MATLAB, MathWorks, Natick). Briefly, the EEG signals were high-pass filtered at 0.5 Hz, and inactive data segments were removed. We then ran AMICA and rejected the artificial component, and re-referenced the data to the common average. The data were then epoched from -3 to +3 s around smartphone taps, and baseline corrected to a pre-tap window (-3 to -1.5 s), referred to as the “relative baseline”. In addition, we extracted a task-independent tonic baseline for each participant from at least of one minute EEG recorded while the participant watched a movie.

### Event-related desynchronization and synchronization peak amplitude

Time-frequency decomposition was performed using newtimef.m from EEGlab toolbox. For each participant, single-trial event-related spectral perturbation (ERSP) were computed for all electrodes placed over left sensorimotor areas. The ERSPs were computed using Morlet wavelet (cycles parameter = [3 0.5]). The ERSP were then averaged across the beta band (13-30 Hz) to obtain single-trial beta power time course. We then get the averaged beta-power wave across trials for electrode in the region of interest (ROI, Fig.1B) and do the baseline correction by subtracting the mean power in baseline window (-3 to -0.15 s relative to the touch). For each electrode, beta suppression (ERD) was defined as the minimum power between −1.0 and 2.0 s and beta rebound (ERS) as the first peak within 1 s after the ERD. Then we selected one electrode in ROI for each participant, based on the largest SNR ratio, defined as (ERS peak − ERD peak) / SD of the baseline (−3.0 to −1.5 s). The group-level beta power time course was obtained by averaging the beta power time courses of the selected electrodes across participants. We also computed a group-level time course after aligning each participant’s data to their ERD peak.

To further assess the independent effects of age and behavior to beta band modulation, we fit robust multiple linear regression models (iteratively reweighted at least squares with bi-square weighting) to predict beta ERD peak or beta ERS peak. To address if the differences were related to the movement free periods, we estimated the beta power from the “baseline” period. The general model was

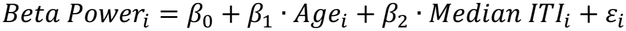

### Mass-univariate regression analysis

To track how the effect of age and behavior changed over time, we fitted point-by-point robust linear models across the temporal window. The models were fitted in peak-aligned (-1.5 to +1.5 s relative to each participant’s ERD minima). Multiple comparisons across time using non-parametric cluster-based bootstrap testing with 1,000 iterations (*a* = .05), as implemented in LIMO EEG toolbox.

## Code and data sharing

The processed data will be available on dataverse.nl upon publication. The custom-written scripts used towards this report has been deposited on https://github.com/CODELABCODELIB/Beta_aging_erpersp_2024

## Acknowledgements

This project was funded by Velux Stiftung (Grant No.1283, awarded to A.G. with Richard Ridderinkhof as co-applicant), and a NWO Takeoff 2 grant to AXITE with Leiden as the knowledge partner. We thank all interns for their assistance for EEG data collection and all participants for their time and effort.

## Gen-AI assisted writing

The authors used Claude (Anthropic, Claude Opus 5.5, accessed Oct 2026) to improve the clarity, grammar of the manuscript text. The AI was used solely for language editing; all scientific content, study design, data collection and analysis, interpretation of results, and conclusions were developed by the authors who take full responsibility for the accuracy and integrity of the manuscript.

## Notes

### Competing Interest Statement

A.G. is a co-founder and chairman of QuantActions AG, and is an advisor for Axite B.V. W.W., O.G., K.R.R. declare no competing interests.

